# Generalized Lotka-Volterra models fit to microbial community profiles reveal context-dependent bacterial interactions

**DOI:** 10.64898/2026.12.14.773913

**Authors:** Aristeidis Litos, José Luis López, Karoline Faust, Bas E. Dutilh, Daniel Rios Garza

## Abstract

In most environments, microbes coexist in complex communities. Community stability and dynamics can be mathematically described with generalized Lotka-Volterra models (gLVs). Growth and interaction parameters in gLVs typically rely on experimental or empirical data. To expand gLVs to large metagenomic datasets, we assessed gLV parameterization by utilizing microbial growth rates from genome sequences and fitting interaction parameters using microbial community profiles from publicly available marine and human gut metagenomes.

We found that fitted interaction strengths vary widely between samples, suggesting that microbial relationships are strongly context–dependent, shaped by environmental factors and community composition. Weak interactions, where neither or only one interaction partner is affected, dominated in both marine and human gut microbiomes, suggesting that neutrality, commensalism, and amensalism represent the prevailing ecological interaction modes. We identified that positive interactions outnumbered negative interactions in natural ecosystems, and explored the interaction profiles and modes., We gained new insights into interactions involving underexplored bacteria. By pairing gLVs with genomic and metagenomic information, we provide a new framework to identify specific patterns and interaction modes in microbial ecology.

**Importance:** Interactions within microbial communities, which directly shape their function and structure, have often been studied using mathematical frameworks. Among these, generalized Lotka-Volterra models (gLVs) are the most commonly used, but require parameters typically derived from experimental data. In this study, we expand the applicability of gLVs by estimating the necessary parameters from genomic and metagenomic information and applying them to real-world datasets. We found that pairwise microbial interactions are dynamic and context-dependent, and that weak interactions tend to dominate in all environments. Furthermore, we found that interaction strengths are not static, but can depend on microbial and environmental context. These results are important for modeling microbial community dynamics.

## Introduction

In most environments, many different microorganisms coexist, forming complex communities whose composition and stability depend on a complex network of interactions^1–3^. Pairwise interactions may be classified based on the effect on the recipient microbe of the interaction as positive, including metabolic cross-feeding^2,3^, and quorum sensing^6–8^, or negative, including antibiotic-mediated killing^9–11^, predation^12,13^, and competition for limiting resources^2,14,15^. Considering the effects of an interaction on both participating microbes, different interaction modes can be defined, ranging from mutualism^3,16,17^, where both interaction parties benefit from the interaction, to competition^3,14,15,18^, where both parties are disadvantaged by the interaction, as well as intermediate interaction types including commensalism^19,20^ or amensalism^19^, where only one party is affected.

Microbial interactions may be dynamic^3,10,21–23^, range in strength^1,17,24,25^, and depend on the environment^26–29^ or the microbial density^23,30^. For example, in co-cultivation experiments of a single pair of microbes, interactions can vary from cooperative to competitive, depending on high or low resource availability, respectively^24,31^. In addition, bacteria may engage in a variety of interactions and ecological strategies, depending on the carbon source^31,32^. Bacterial interactions may also change depending on the presence of a third species^33^. This illustrates how the range and consistency of microbial interactions are highly environment-dependent.

Characterizing the nature and strength of microbial interactions is challenging because they are rarely directly observable. Experimental approaches, including co-culture assays^34–37^, microfluidic devices, and time-lapse imaging, have provided valuable mechanistic insights into specific interaction pairs^4,36,38,39^. To quantify interactions, changes in growth^40,41^, population size, and phenotypes such as the production of exometabolites^34,35,37,41,42^ are calculated and associated with interaction strengths. These quantifications are valuable, but difficult to scale to community level and across different biomes.

Mathematical frameworks are promising tools to assess microbial interactions at the scale of natural communities^21,26,27,30,43,44^. Generalized Lotka-Volterra (gLV) models^38,45^, one of the most widely used frameworks^46^, contributed to our understanding of (i) the complexity-stability trade-off^34^, (ii) keystone species in synthetic communities^35,45^, (iii) alternative steady-states in changing environments^34,43^, (iv) characterisation of ecological strategies between microbial pairs^34,35,46^, and (v) assessment of the susceptibility of microbial communities to invasion^22,47^ among other applications.

In this study, we fitted gLV models to real-world microbial community datasets to compute interaction parameters between different bacteria. This approach allows us to assess the variability in strength and directionality of pairwise bacterial interactions in different ecosystems. Our approach provides a unique opportunity to investigate the interaction modes of microbes across biomes by combining mathematical modelling with real-world microbiome data.

## Materials and methods

### Datasets

We set out to fit gLV models to publicly available datasets from two distinct biomes: marine and human gut. To evaluate the influence of the environment on microbial interactions, we retrieved 866 samples from the MGnify^48^ database associated with temperature or salinity metadata in the marine biome (Supplementary Table ST1); we refer to this as the Aquatic dataset. For the human gut, we obtained two early-life microbiome studies from MicrobiomeDB^49^: the Bangladesh 5-year cohort^50^ (271 samples, referred to as the Children dataset) and the DailyBaby study^51^, consisting of 166 samples. For these datasets, we used age and birth delivery method as environmental metadata parameters, since they have been associated with changes in the early life microbiome^51,52^.

### Preprocessing

To unify the taxonomic annotations of our samples, we mapped the microbial community profiles to the NCBI taxonomy^53^. Specifically, operational taxonomic units (OTUs) from all datasets were translated to NCBI taxonomy names using the NCBITaxa class of the ete3^54^ library in Python. Taxonomic assignments were aggregated at the genus level for subsequent analyses. This process identified 2,060 genera in the Aquatic dataset, 171 in the Children dataset, and 148 in the DailyBaby dataset.

To exclude rare taxa in all datasets, we applied a prevalence threshold, removing genera that were present in <20% of samples per dataset. After filtering, the Aquatic dataset contained 246 genera, while all genera in the Children and DailyBaby datasets met the inclusion criterion. To address sparsity introduced by this filtering, samples were further screened based on alpha diversity (richness). Samples with low richness (<10 observed genera) were excluded. This step reduced the Aquatic dataset to 832 samples, whereas the Children and DailyBaby datasets remained unchanged. Finally, microbial community compositions were normalized to relative abundances by dividing read counts by the total number of reads per sample^46^.

### Predicting genus-specific maximal growth rates

To introduce biological information in our gLV models, we estimated growth rates for each genus. Common practices include experimental growth rate calculations^55,56^, samples from random distributions^57^, or fixed values. Here, we predicted growth rates using the gRodon package^58^, for each genus, with genome sequences and annotations obtained from the BV-BRC^59^ database. For each genome, we computed the Predicted Minimum Doubling Time (PMDT) and transformed it into the maximal growth rate^58^ using Equation 1.

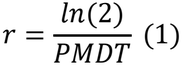

where r represents the maximal growth rate per hour (h^-1^). As the model performs poorly for very slow-growing organisms, we excluded outlier genomes (with PMDT>10). We derived the genus-level maximal growth rate as the mean of the maximal growth rate of all genomes corresponding to the genus (Supplementary Table ST2).

### Fitting interactions from compositions using generalized Lotka-Volterra models

We fitted microbial interaction parameters using a generalized Lotka–Volterra (gLV) model defined as Equation 2.

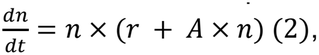

where n denotes the vector of microbial abundances at the genus level, r represents the taxon-specific growth rate vector, A is the interaction matrix, and × represents element-wise multiplication.

We fit interaction matrices individually for each sample using the lmfit package^60^ in Python by applying the L-BFGS-B optimization algorithm and minimizing the cosine distance between real and modeled community compositions. We start from a microbial community profile n(t=0), derived from a Dirichlet distribution^61^ (α=1), and an initial interaction matrix, with self-interactions fixed at −1 to represent intraspecific competition, and all other interaction terms set to zero^62,63^. This initialization minimized computational demands while reflecting an unbiased starting assumption that taxa initially do not interact. Assigning self-interactions a value of –1 additionally represents intraspecific competition for identical resources and provides a normalized reference point for model scaling. We then simulate microbial community profiles based on n(t=0) and the initial interaction matrix, and compare the resulting microbial community profile with a target microbial community profile, i.e. a profile derived from one of our three datasets. The algorithm fits the interaction values to minimize the cosine distance between the modeled and target community profiles.

Fitted interactions were constrained within a range of −1 to +1, so that no taxon exerts competitive pressure greater than that of self-competition. Bounding all interaction strengths within the –1 to 1 range prevented divergence during numerical integration and preserved biological plausibility, ensuring that inhibitory or facilitative effects remained proportional to population size.

### Statistical tests

To assess the influence of the environment on microbial interactions, we analyzed the relationships between environmental metadata parameters and the inferred interaction strengths for each genus. Specifically, we evaluated correlations between environmental parameters and both the signed interaction strengths and their absolute values. To assess differences across environmental conditions, we utilized the Kruskal–Wallis test as implemented in scipy.stats.kruskal in Python. In addition, to assess differences in the statistical distributions of interaction strengths, we used the Kolmogorov–Smirnov test (scipy.stats.ks_2samp). To assess the skew of all distributions, we calculated the Fisher-Pearson coefficient of skewness (FPCS, scipy.stats.skew).

All resulting p-values were adjusted for multiple hypothesis testing using Bonferroni correction.

### Classification of ecological interaction modes

To assess the ecological interaction modes of microbes in our datasets, we compared pairwise interactions, calculated independently for each run. For each pair of genera A and B, we collected all fitted interactions from A to B (A_A|B_) and from B to A (A_B|A_). We then calculated z-scores for each observed interaction by comparing it with all interactions calculated for the dataset, and used them to define interaction modes as explained in Table 1.

**Table 1.** Definition of ecological interaction modes for a pair of genera A and B, depending on z_A|B_ and z_B|A_. The symbols represent inhibition (z < -1, ⊣), neutral interaction (−1 < z < 1, –), and facilitation (z > 1, →).

|  | z<sub>B\|A</sub> < -1<br>B ⊣ A | -1 ≤ z<sub>B\|A</sub> ≤ 1<br>B – A | z<sub>B\|A</sub> > 1<br>B → A |
|---|---|---|---|
| z<sub>A\|B</sub> <1<br>A ⊣ B | Competition | Amensalism | Exploitation |
| -1 ≤ z<sub>A\|B</sub> ≤ 1<br>A – B | Amensalism | Neutrality | Commensalism |
| z<sub>A\|B</sub> > 1<br>A → B | Exploitation | Commensalism | Mutualism |

## Results and discussion

To infer microbial interactions from metagenomes, we used three datasets derived from aquatic or human gut biomes. The aquatic dataset consisted of 832 samples from six studies extracted from the MGnify^48^ database (Supplementary Table ST1) and metadata including temperature and salinity values collected at the sampling sites. For the human gut biome, we selected two large datasets from separate studies, including the Children dataset, comprising 271 samples, and the Infants dataset, comprising 166 samples. Both these studies sampled fecal material and were chosen because their associated metadata included information about the age of the children at the time of collection.

### Parameterizing the gLV model

To compute the strength and direction of interactions, we fitted generalized Lotka-Volterra (gLV) models to all samples in the three datasets (see Methods Equation 1). We identified 509 genera across all datasets (246 in the Aquatic, 271 in the Children, 166 in the Infant dataset) with prevalence per dataset of >20%. At the species rank, we found fewer than 100 species across all datasets passing this prevalence filter, so we focused on genera as the best sampled taxonomic rank^64^. To fit the interaction matrices, we used microbial community composition profiles n and growth rate estimates r (see Methods Equation 1) as input, and extracted fitted interaction matrices (notated as A in Figure 1).

**Figure 1.**
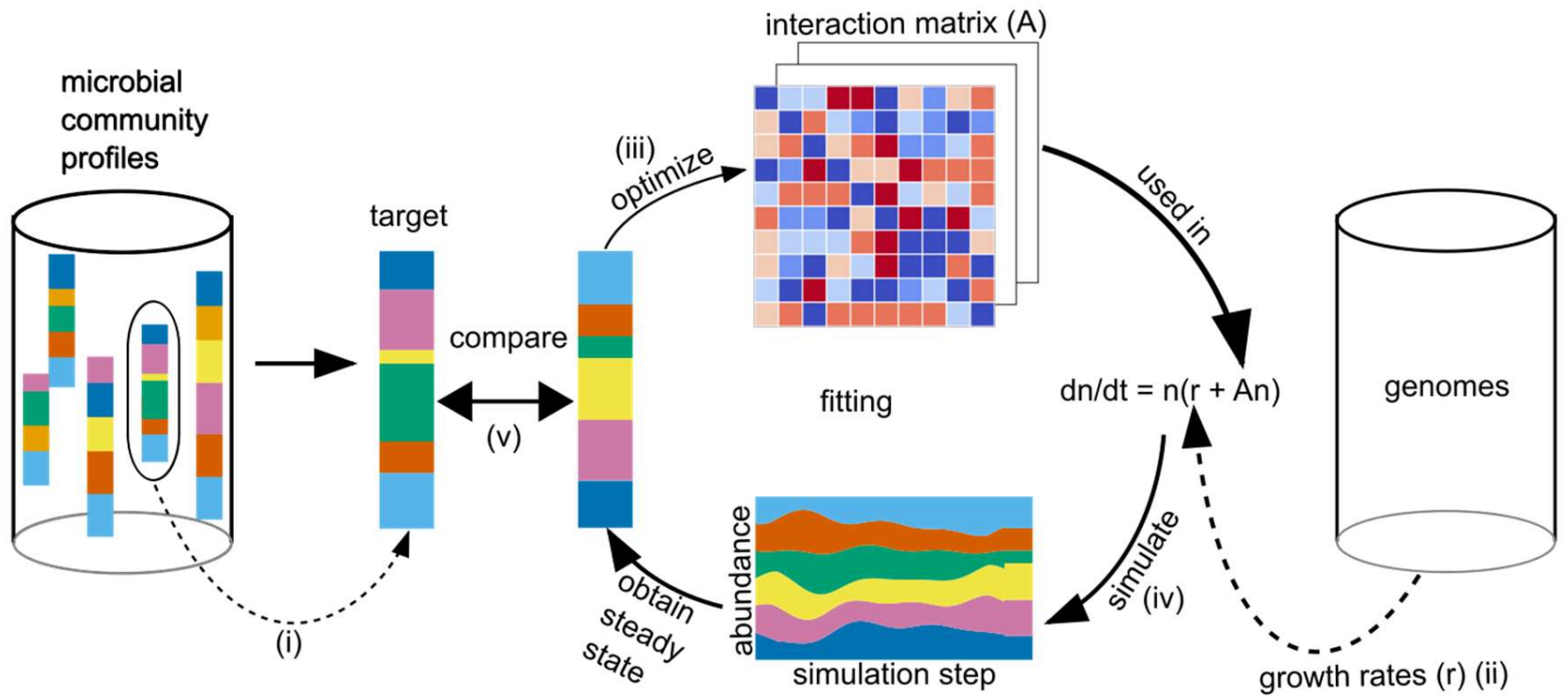
Overview of the analysis pipeline to fit interaction matrices A to microbial community profiles by using the generalized Lotka-Volterra (gLV) model (see Methods for details). (i) Microbial community profiles were selected from public databases, including MGnify (Aquatic Dataset) and MicrobiomeDB (Children and DailyBaby datasets). (ii) Maximal growth rates (r) were estimated based on genome sequences in the BV-BRC database by using genome-wide codon usage bias^58,65^. We derived the genus-level maximal growth rate as the mean of all genomes in the genus. (iii) Interaction matrices A were fit by (iv) performing dynamic gLV simulations and (v) comparing steady-state community profiles to those derived from the metagenomes.

### Interaction strength distributions differ between biomes

We fitted 608,062 pairwise interactions in the Aquatic dataset, 211,538 in the Children dataset, and 133,200 in the DailyBaby dataset. Comparing the distributions of inferred interaction strengths in the three datasets (Figure 2A-C), we found that most interaction strengths did not deviate far from the zero initialization value during optimization, which may reflect the prevalence of neutral or weak interactions in these communities.

**Figure 2.**
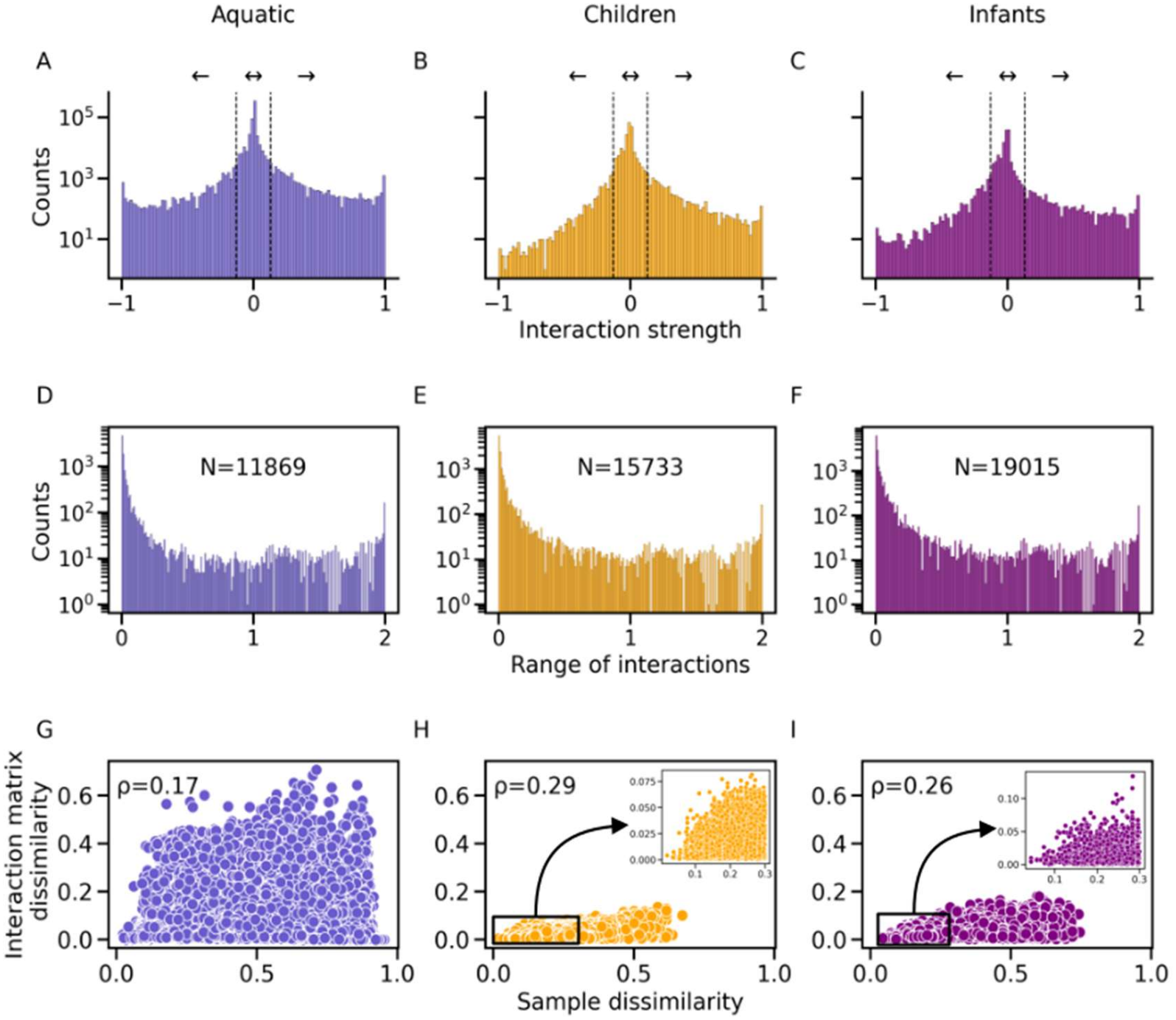
(A-C) Histograms (log scale) of all interaction strength values between genus pairs observed in the Aquatic (A), Children (B), and Infants (C) datasets. Dashed lines indicate the z-score thresholds for negative (interaction strength z < -1, left dotted line, ←), neutral (interaction strength -1 < z < 1, between the dotted lines, ↔), and positive (interaction strength z > 1, right dotted line, →). (D-F) Histograms (log scale) of the interaction strength ranges for all pairs of bacterial genera in the Aquatic (D), Children (E), and Infants (F) datasets. (G-I). Scatterplots showing the relationship between interaction matrix dissimilarity (y-axis) measured in mean square dissimilarity and sample composition dissimilarity measured in cosine distance at the genus rank (x-axis) for the Aquatic (G), Children (H), and Infants (I) datasets. Spearman’s correlation coefficient ρ is annotated in the top left corner.

To quantify this, we defined negative, neutral, and positive interactions by calculating z–scores of all the interaction values per dataset (Figure 2A-C). Interactions with z-scores less than -1 (z < -1) were classified as negative. Interactions within one standard deviation of the mean (|z| ≤ 1) were classified as neutral. Interactions with z-scores higher than 1 (z > 1) were classified as positive. The Aquatic dataset had 92% neutral interactions (561,744 out of 608,062), the Children dataset 93% (195,743 out of 211,538), and the Infant dataset 91% (121,951 out of 133,200), supporting the notion that the majority of taxa does not have a net effect on one another in many environments^27–29^.

To investigate whether positive or negative interactions were more prevalent, we calculated the Fisher-Pearson coefficient of skewness (FPCS) of the whole distribution, as well as the log_2_ positive-to-negative interactions ratio. The Aquatic dataset had an FPCS of 1.04, showing 1.5 times more positive than negative interactions. The Children dataset had the highest FPCS in both metrics, with an FPCS of 3.34, as well as 1.7 times more positive than negative interactions. The Infant dataset had an FPCS of 3.19, with 1.13 times more positive than negative interactions. Our results suggest that despite the wide arsenal that bacteria possess to negatively affect others^10,15,66,67^, in natural ecosystems and the human gut cooperative interactions prevail. This could be a result of metabolic cross-feeding between microbes^3,68–72^.

As we applied a 20% prevalence threshold to the genera when calculating interaction values, many bacterial interacting pairs were present in multiple samples within a dataset. This allowed us to investigate the variability in pairwise interaction strengths across samples. For each pair of genera, we gathered the fitted interaction values from all samples where they co-occurred. Figures 2D-F show that, for the majority of pairs, the interaction values lay within a narrow range (0-0.25, 82-83%), while 6-8% were moderately variable (0.25-1.00), 5-6% varied widely (1.00-1.75), and 3-4% had very wide interaction ranges (1.75-2.00). If a given genus pair has a wide or very wide interaction range, it means that we observed both positive and negative interaction values in different samples, suggesting that the mode of interaction depends on the environment.

To understand the underlying cause of the variability in interaction strengths, we investigated whether samples with similar microbial composition yielded similar interaction matrices. To do this, we calculated the pairwise mean square dissimilarity between all inferred interaction matrices and determined the correlation with the cosine dissimilarity between samples (Figure 2 G-I). Especially in the gut datasets, we observed that highly similar samples also yielded similar interaction matrices (inset), although this effect became less prevalent in more distant samples.

### The ecological and taxonomic distribution of interaction modes

To characterize the types of ecological relationships among genera, we analyzed interaction strengths for all genus pairs in both directions (i.e A|B and B|A). Interaction patterns were similar across the three biomes (Table 1, Figure 3). Neutrality accounted for 88% of all interaction pairs in the Aquatic dataset, 83% in Children, and 87% in Infants. Commensalism was the second most common interaction type in all biomes (6%, 9%, and 7% of the pairs, respectively), and amensalism accounted for 2%, 3%, and 3% of the pairs, respectively. Strong bidirectional interactions, i.e. mutualistic, competitive, and exploitative, comprised altogether less than 8%, 5%, and 4% of pairs in the respective datasets. To assess whether the interaction modes were over- or under-represented in each of the three datasets, we computed an expected distribution by randomly sampling negative, neutral, and positive interactions from the distribution of interactions of each dataset (Figure 3D-F). We observed that all interaction modes were significantly different than the expected (p-value <0.001) on all datasets.

**Figure 3.**
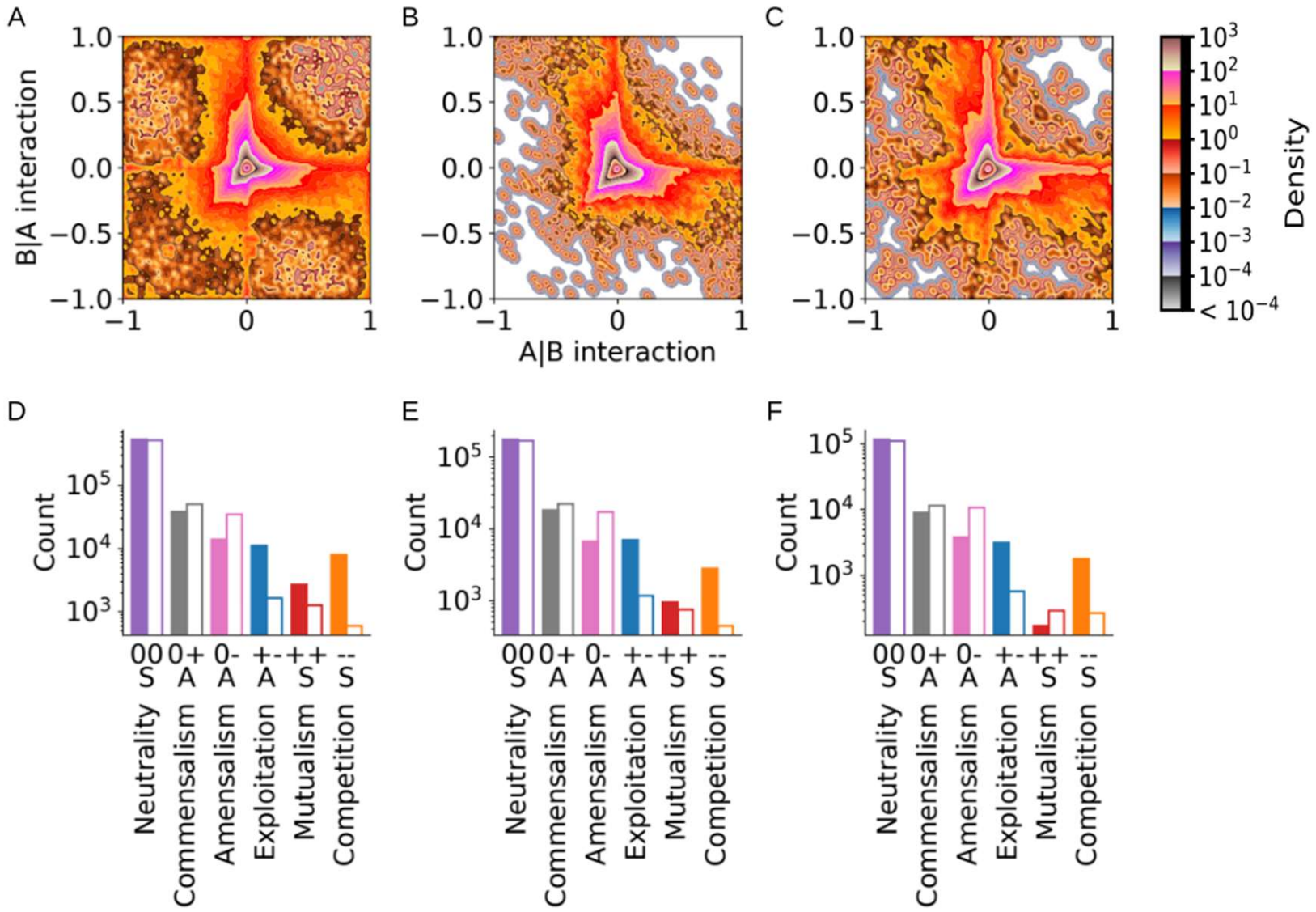
Interactions and interaction modes per dataset. Density plots show all interactions in the Aquatic (A), Children (B), and DailyBaby (C) datasets. For a given pair of bacterial genera A and B all interactions are illustrated (i.e. where A is the donor and B is the recipient as well as interactions where B is the donor and A is the recipient). Barcharts of number of interaction modes in the Aquatic (D), Children (E), and DailyBaby (F) datasets in logarithmic counts (filled bars) compared to the expected when drawing the same number of negative, neutral, and positive interactions from the distribution of interactions of each dataset. Neutral interactions are annotated with a 0, positive interactions are annotated as +, while negative interactions are annotated as -. Symmetric interaction modes are annotated with S, while asymmetric interaction modes are annotated with A.

To explore whether these strong bidirectional interaction patterns are caused by specific genus pairs, we compared the interaction distributions of each genus pair (A|B and B|A). We observed that a minority of genus pairs had significantly asymmetric interaction distributions, i.e. different for A|B and B|A: 8% in the Aquatic dataset (1,964 out of 23,738 pairs), 17% in the Children dataset (1,342 out of 7,800 pairs), and 9% in the Infants dataset (902 out of 10,150 pairs, Supplementary Figure SF4D-F).

Overall, neutral interactions consistently dominate the natural ecosystems studied here, partially explaining the success of neutral microbiome models^67–69^. The ∼10-20% non-neutral interactions, including over-represented strong bidirectional interactions, and under-represented commensal/amensal interactions, remain important in shaping microbial communities.

To examine whether particular taxa consistently adopted similar interaction modes, e.g. they were always dominant in exploitative relationships, we mapped the identified interaction modes onto the taxonomic trees of each dataset (Supplementary Figure SF1-3). Across all biomes, certain clades participated in multiple interaction modes with high frequency, while others showed limited or no representation across interaction modes. These patterns suggest that while some taxa display flexible ecological behavior, others occupy more specialized and constrained ecological niches. For instance, in the family *Bifidobacteriaceae*, including the genus *Bifidobacterium* (Supplementary Figure SF2), was involved most often in competition (1%), and secondarily in amensal interactions (28% as unaffected and 13% as disadvantaged), as early colonizers of the infant gut^70,71^, while *Faecalibacterium* was involved in the highest proportion of exploitative interactions as the disadvantaged bacterium (4%, Supplementary Figure SF3). We propose that this effect may be due to *Faecalibacterium*’s limited ability to compete for resources in the human gut. In addition, it produces butyrate as an exometabolite^66^ which can be used by other gut bacteria. We further explored the genus *Bdellovibrio* as it is known to predate on bacteria^78^. We observed that *Bdellovibrio* was involved in 266 occurrences of exploitation in our dataset as benefited (Supplementary Table ST6).

### Interaction strengths depend on environmental factors

To identify bacterial pairs whose interaction strength could be shaped by environmental conditions, we examined correlations between environmental metadata parameters and the directional interaction strengths of every pair of genera (Figure 4, Supplementary Table ST3). In the Aquatic dataset, we observed that 3% of the total genus pairs had a significant correlation with salinity, pH, or temperature (Figure 4A), while that number slightly increased to 4% for the geographic location of the samples (Figure 4B). In the human gut (Figure 4C), 4% of genus pairs significantly correlated with one of the metadata fields. This suggests that the effect of environmental parameters in microbial interactions is genus-specific.

**Figure 4.**
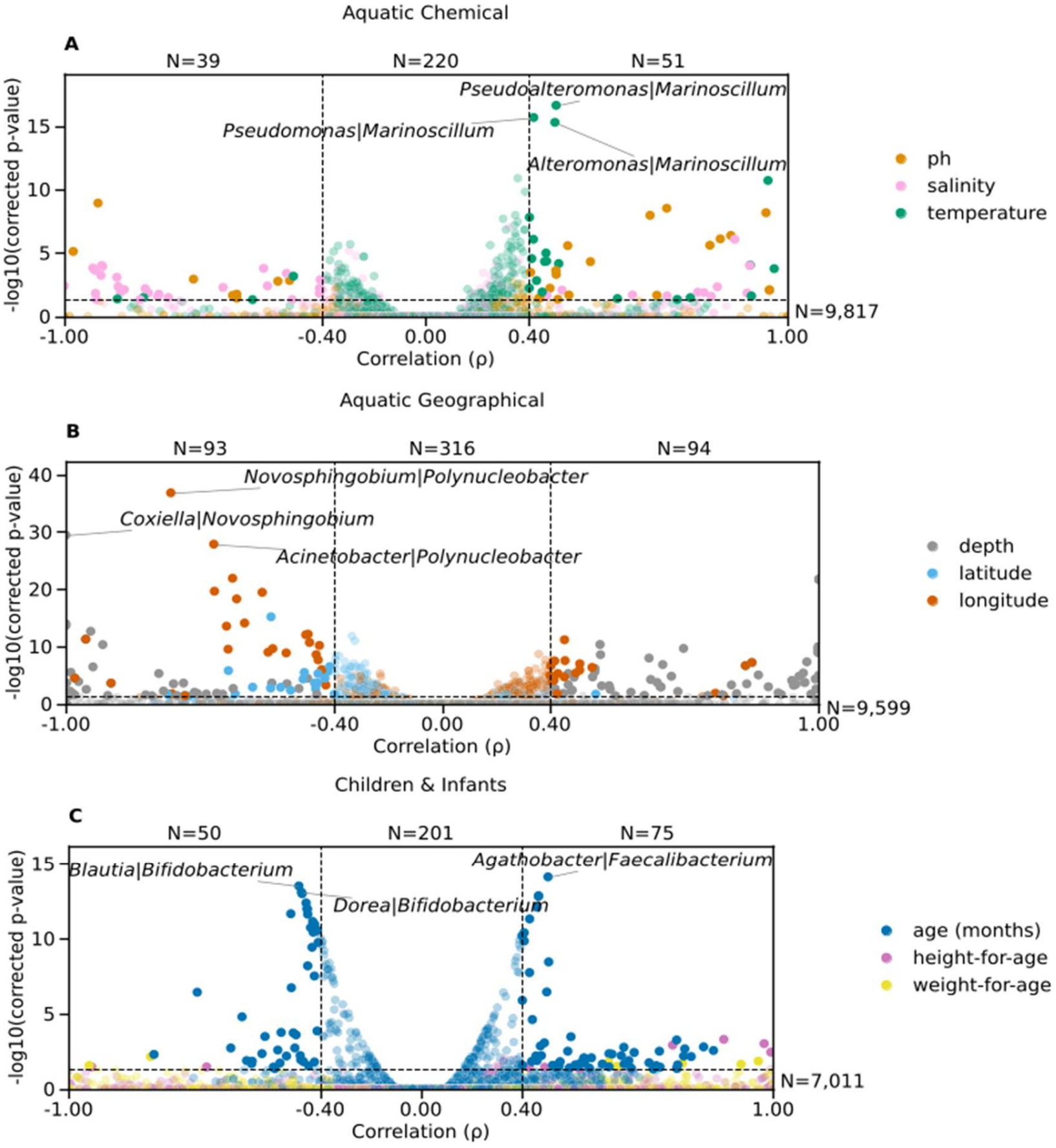
Volcano plots of correlation coefficient (ρ) of interaction strengths and metadata parameters and statistical significance as negative log_10_ of the Bonferroni-corrected p-value. Metadata fields split into chemical (A), geographical (B) for the Aquatic dataset, while Children and Infants datasets (C) share their metadata fields. Dotted lines represent cutoff values for the correlation coefficient (ρ) of 0.4 (vertical) and Bonferroni-corrected p-value of 0.05 (horizontal). The number of genus pairs in each region of the plot is indicated with N.

### Insights into the interaction dynamics of underexplored genera

An interesting example that arose when examining the correlations of metadata fields and interaction strengths was that of *Marinoscillum* (Figures 4A, 5). This genus was involved in the three interactions with the highest temperature correlations. *Marinoscillum* was involved in strong interactions between 15-30°C, while at other temperatures, the interactions were mainly neutral. Between 15-30°C, the interaction strengths increased with temperature (Figure 5), and this pattern was consistent among six of the eight genera pairs with the highest temperature correlation (Figure 5). In datasets with other temperatures, *Marinoscillum also* benefited from these six genera as a commensal (1,037 times). Overall, *Marinoscillum* benefited 351 times in exploitative relations, and 2,073 times as a commensal. Since *Marinoscillum* is represented by only eight strains (three species) in the BacDive^73^ database, and 26 strains in the GTDB^74^ database, these results provide a first glimpse into the ecological interactions of this understudied genus, while further characterization and analysis are needed to explore the underlying mechanisms.

**Figure 5.**
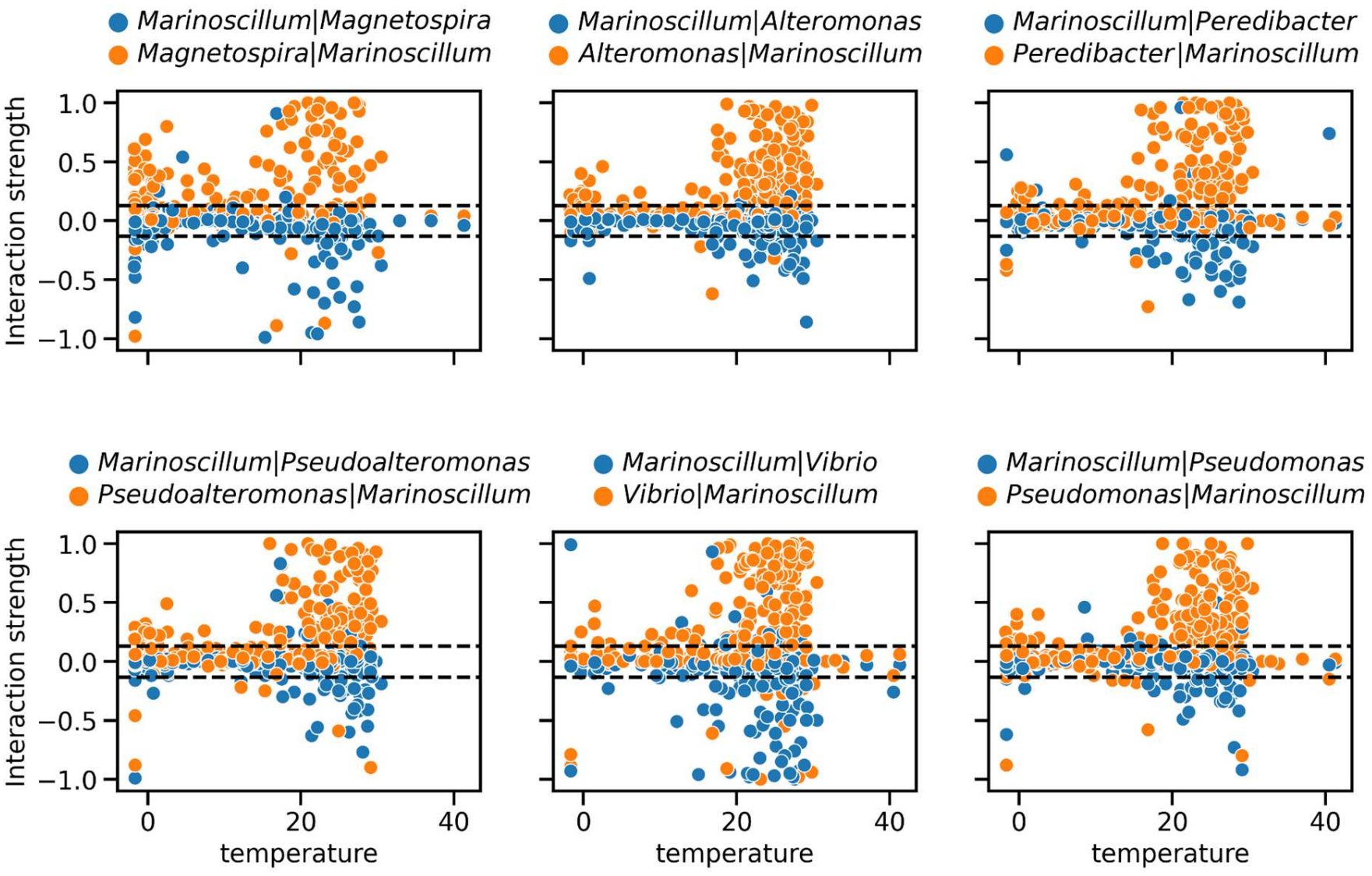
Interaction strength of the genus *Marinoscillum* at different temperatures. The pairs involving *Marinoscillum* and the genera *Magnetospira* (A), *Alteromonas* (B), *Peredibacter* (C), *Pseudoalteromonas* (D), *Vibrio* (E), and *Pseudomonas* (F) had the highest correlations with temperature in the Aquatic dataset. The dashed lines indicate the neutral interaction thresholds.

### Validation against other microbial interaction datasets

To compare our predicted genus-genus interaction strengths with other sources of microbial interaction values, we used four reference collections: the Mi–atlas^73^, BactInt^74^, MicrobioRel^75^, and PairInteraX^27^ datasets. These sources reported 5, 69, 168, and 226 interaction pairs, respectively, based on co-culture experiments (Mi-atlas, PairInteraX) and text mining (BactInt, MicrobioRel). We calculated 97,616 interactions involving pairs from all sources in our analysis, 878 interactions involving pairs from the Mi-atlas, 21,472 from the BactInt, 25,182 from the MicrobioRel, and 50,084 from the PairInteraX dataset. We identified interactions with the same for every pair in the PairInteraX dataset (Supplementary Table ST4) within the distribution of interactions of the reported pairs.

Notably, mutualistic interactions involving genera from these sources were about four times more common than competitive interactions, an inverse pattern to the overall interaction modes across biomes, where competitive interactions were about four times more common than mutualistic interactions (Supplementary Table ST5).

Similarly, exploitative relationships were about three times more common than amensal relationships, contrasting with the pattern on all the three datasets, where that ratio was approaching 1:1 (Supplementary Table ST5). These observations, alongside the lower percentage of neutrality (73% on the literature-reported pairs versus 87% of the interaction modes across the three datasets), support the conclusion that the bacterial pairs that were reported to interact in these independent datasets were also predicted to interact in our framework. This indicates that gLV applications on metagenomic datasets can capture specific dynamics.

## Conclusions

Microbial interactions play a central role in shaping community structure and have long been a focus of ecological and systems biology research. Applying generalized Lotka–Volterra (gLV) models to real-world microbiome datasets allowed us to predict pairwise interaction values and explore their distribution across samples. By incorporating datasets from diverse environmental conditions and fitting interaction matrices for each context, we captured a broad spectrum of potential interaction strengths and interaction modes.

### Interactions as a distribution

Pairwise microbial interactions are not a fixed property of the bacteria involved, but can change depending on the context^76–78^. For example, a recent screen of 720 *Pseudomonas* isolates showed that interactions with *Bacillus subtilis* depended on medium composition and culture conditions, but were also consistent with taxonomy, correlating with the presence of a specific biosynthetic gene cluster^79^. This is also observed in plant-microbe interactions, where closely related *Pseudomonas fluorescens*, *Rhodococcus*, or *Xanthomonas* strains can either promote plant growth or cause disease^80–82^. This strain-level variability in ecological interactions means that our genus-level aggregation necessarily leads to distributions of interaction values with substantial variability. Genera can be robustly annotated in metagenomic data, and taxonomically aggregating the results facilitates interpretation. By calculating microbial interactions in a range of samples, we obtained genus-level distributions of interaction strengths and explored the community-dependency and environmental factors that shape interaction strength and sign. Generalization to the genus rank also allows us to detect the most robust interaction patterns across a wide range of samples.

### Limitations of the gLV framework

Application of gLV models allowed us to gain insights into the interactions and interaction modes of microbes in natural communities, but there are limitations. Our analysis relies on pairwise microbial interactions and does not yet incorporate higher-order interactions, which can play critical roles in structuring real ecosystems^66^. Integrating such complexity represents an important direction for future work. Furthermore, by calculating the growth rates for all genomes that belong to a genus in the BV-BRC^59^ database, we integrate growth rates of multiple strains and even species with different physiologies into one growth rate to represent the entire genus.

Overall, our study provides a comprehensive view of the interaction ranges of diverse microbes from human gut and aquatic ecosystems. We demonstrated that even foundational gLV formulations can yield meaningful insights into the interaction modes, pairwise dependencies, and emergent community structure when applied systematically to large-scale, real-world datasets.

## Data availability

Datasets presented here are publicly available in MGnify (https://www.ebi.ac.uk/metagenomics), MicrobiomeDB (https://microbiomedb.org/mbio/app).

Code for all the steps of the analysis and plots is available at : https://github.com/danielriosgarza/ecometadist

## Author contributions Declaration of interests

Authors report no conflict of interests in this work.

## Acknowledgements

The authors would like to thank Swapnil Prakash Doijad for his valuable assistance with access to the databases, and the establishment of a slurm system pipeline for the analysis, and Varada Khot for her valuable input on interpretations and the manuscript.

## Supplementary information

**Supplementary Figure SF1.**
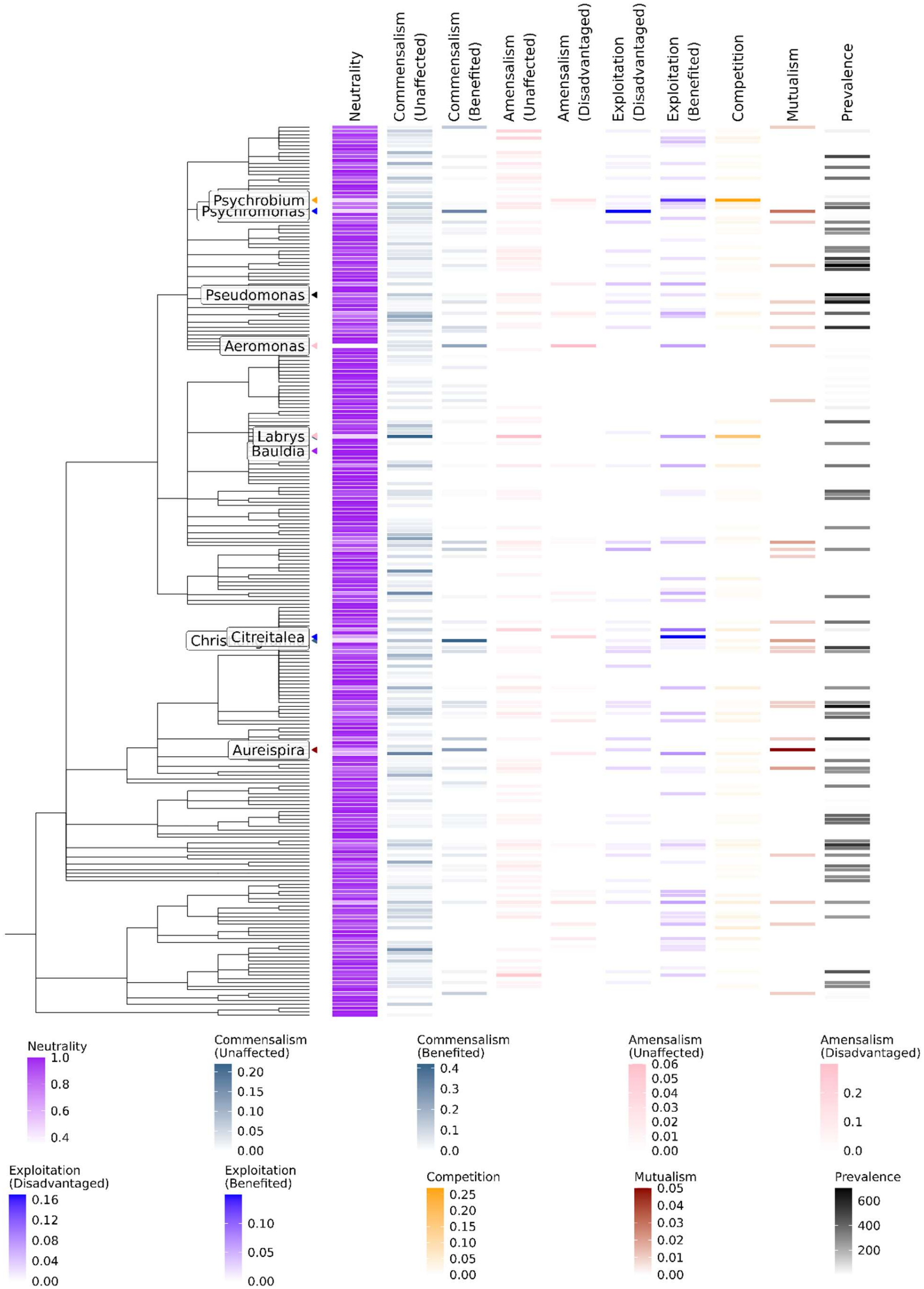
Taxonomic tree of all genera found in the Aquatic dataset. The corresponding heatmaps illustrate the proportion of interaction modes in which each genus participated, while the gray gradient indicates the prevalence of each genus within the dataset. For asymmetric interaction modes, the role of each genus in the interaction mode is also annotated. Highlighted are the genera with the highest relative proportion for the corresponding interaction mode.

**Supplementary Figure SF2.**
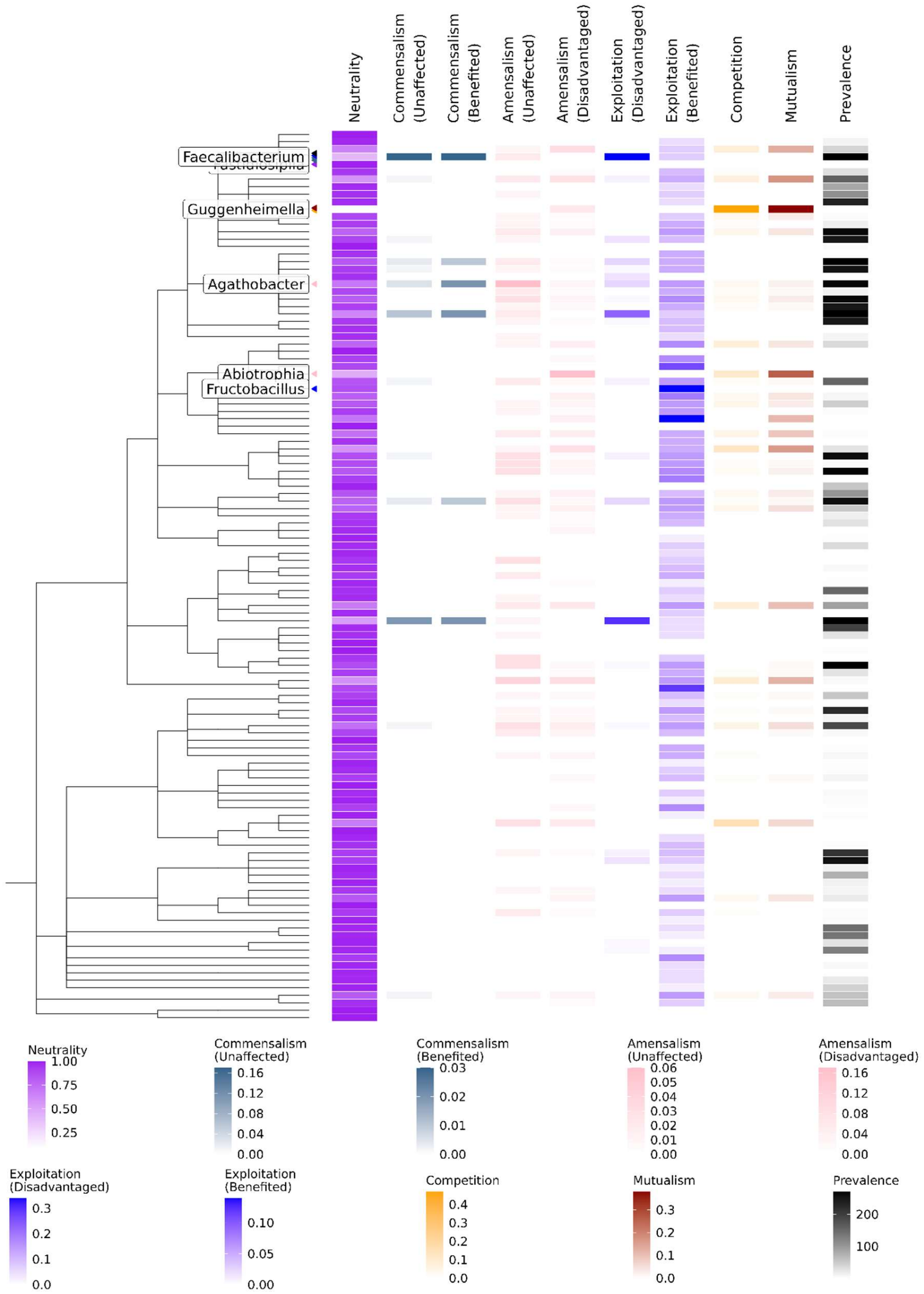
Taxonomy tree of all genera found in the Children dataset. The corresponding heatmaps illustrate the proportion of interaction modes in which each genus participated along the gradient, while the gray gradient indicates the prevalence of each genus within the dataset. For asymmetric interaction modes, the role of each genus in the interaction mode is also annotated. Highlighted are the genera with the highest relative proportion for the corresponding interaction mode.

**Supplementary Figure SF3.**
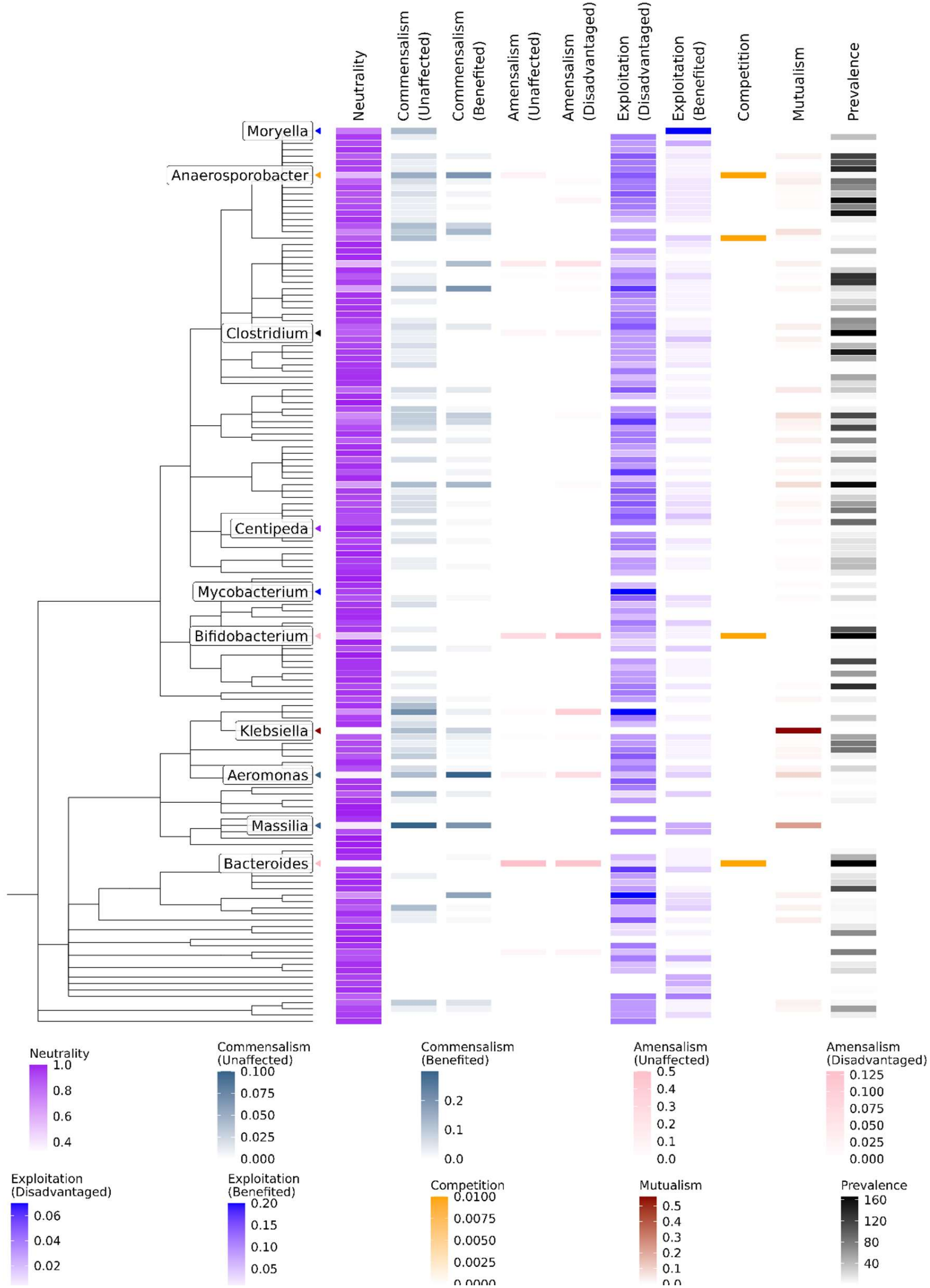
Taxonomy tree of all genera found in the Children dataset. The corresponding heatmaps illustrate the proportion of interaction modes in which each genus participated along the gradient, while the gray gradient indicates the prevalence of each genus within the dataset For asymmetric interaction modes, the role of each genus in the interaction mode is also annotated. Highlighted are the genera with the highest relative proportion for the corresponding interaction mode.

**Supplementary Figure SF4.**
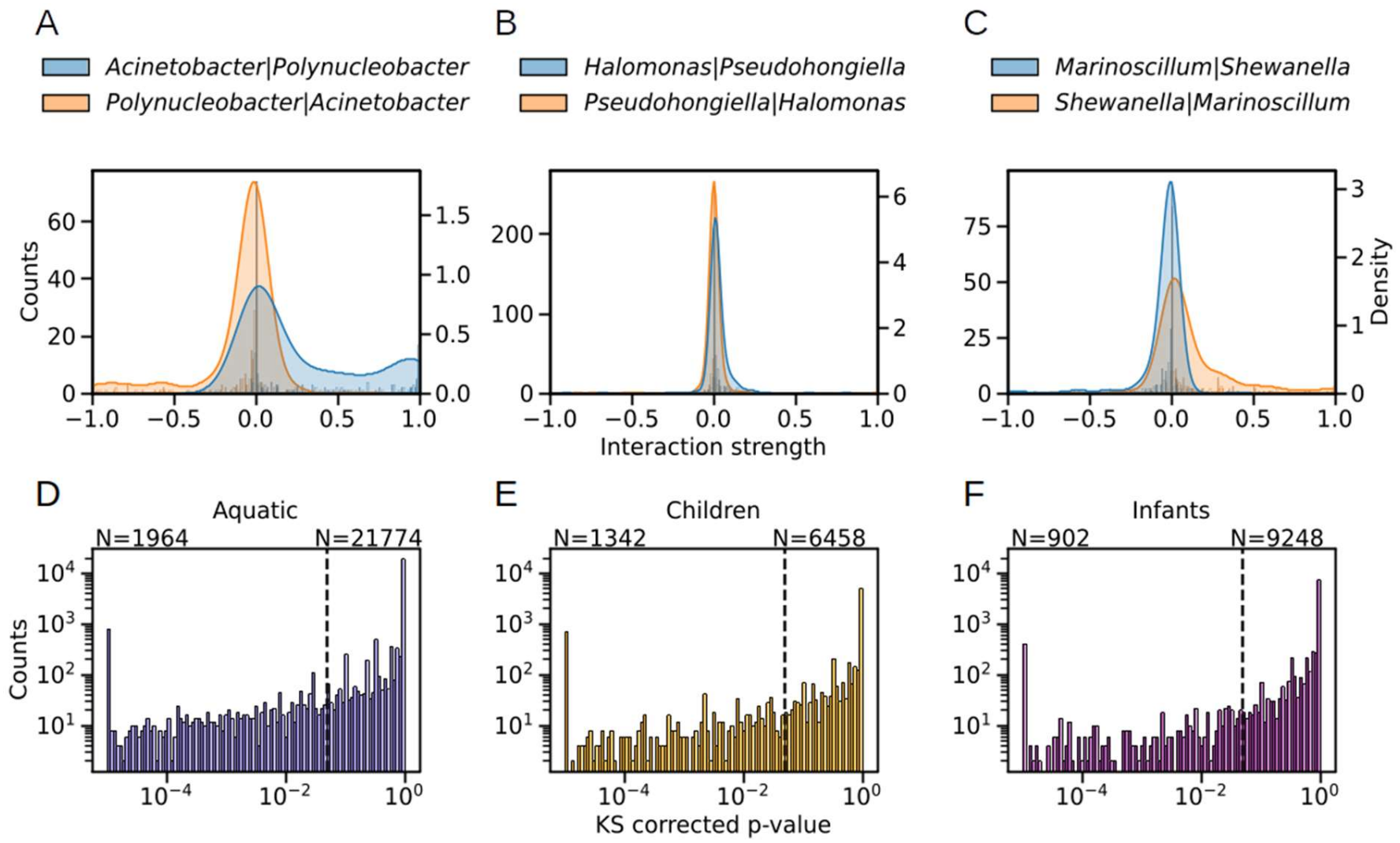
Histograms and their associated density plots of the interaction strengths of the *Acinetobacter*|*Polynucleobacter* (A), *Halomonas*|*Pseudohongiella* (B), and *Marinoscillum*|*Shewanella* (C) genus pairs in the Aquatic dataset. Histograms (log scale) show the distribution of Kolmogorov-Smirnov p value comparing the direction of pairwise A|B or B|A interactions in the Aquatic (D), Children (E), and Infants (F) datasets. The dotted line represents a p-value of 0.05 as a significance threshold. The number of pairs above or below this threshold are indicated.

